# An empirical benchmark of reference linkage disequilibrium for multi-ancestry fine-mapping

**DOI:** 10.64898/2026.11.30.770261

**Authors:** Qin He, Kai Yuan, Junhan Zhao, Hailiang Huang, Benjamin M. Neale, Ran Cui, Siwei Chen

## Abstract

Multi-ancestry fine-mapping benefits from ancestry-specific linkage disequilibrium (LD), but in-sample LD is often unavailable. We present empirical benchmarking, complementary to previous analyses in simulated settings, of multi-ancestry fine-mapping using well-chosen reference panels against published in-sample schizophrenia fine-mapping. We show that ancestry-aware methods using reference LD recover the same top variant at 83–92% of loci, compared with 50–69% for methods using merged LD, while maintaining comparable fine-mapping precision. These findings show that well-matched reference LD provides robust fine-mapping results when in-sample LD is inaccessible.

## Main

Statistical fine-mapping increasingly leverages differences in linkage disequilibrium (LD) across ancestries to distinguish correlated candidate causal variants identified by genome-wide association studies (GWAS). Multi-ancestry methods such as SuSiEx^1^, MultiSuSiE^2^ and MESuSiE^3^ jointly analyze ancestry-specific association statistics and LD to improve variant prioritization. While LD estimated from the same GWAS participants (in-sample LD) is generally preferred^4,5^, individual-level genotype data are often inaccessible, particularly for large consortia combining multiple cohorts and ancestries. This limits the application of multi-ancestry fine-mapping even when ancestry-specific GWAS summary statistics are available.

Large and increasingly diverse biobanks provide an alternative source of ancestry-matched reference LD^6–8^. Although reference LD has been evaluated in simulations^2,9^, whether it can reproduce in-sample multi-ancestry fine-mapping in real GWAS data remains unclear. Here, we evaluated ancestry-specific reference LD against published in-sample fine-mapping of the Psychiatric Genomics Consortium schizophrenia GWAS (PGC3-SCZ)^10^, performed with SuSiEx using European and East Asian in-sample LD estimated from the GWAS participants, providing a direct empirical benchmark. The availability of both ancestry-specific summary statistics and published in-sample fine-mapping results¹ enables comparison using the same underlying association data (Fig. 1a). Because the published results represent statistical fine-mapping estimates rather than experimentally established causal variants, we assessed concordance with the benchmark rather than causal accuracy (Methods; Supplementary Fig. 1).

**Figure 1.**
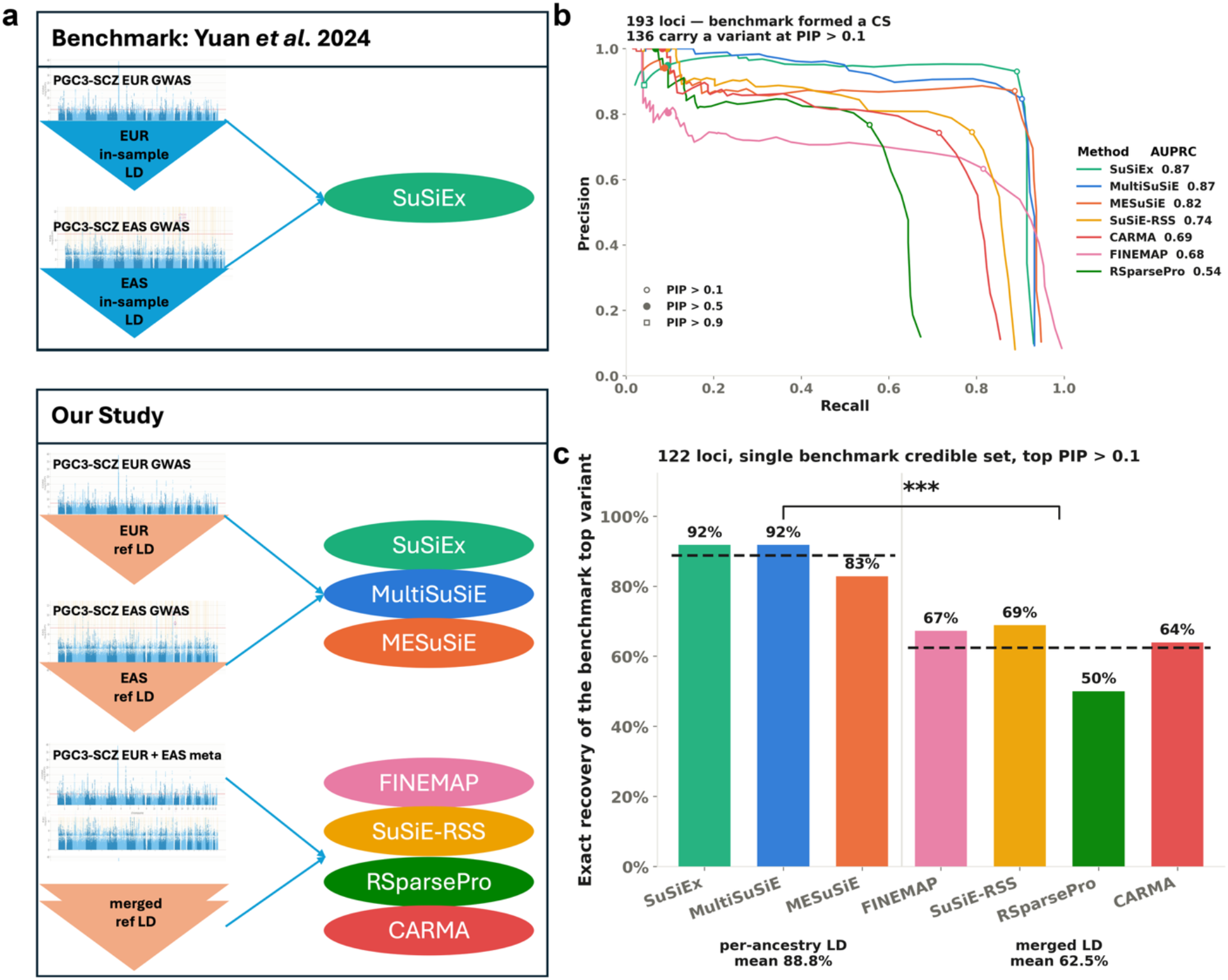
Study design and concordance with in-sample fine-mapping. **a**, Study design. Top: the published SuSiEx fine-mapping of PGC3-SCZ using European and East Asian in-sample LD (benchmark). Bottom: the present study, using reference LD. Three ancestry-aware methods (SuSiEx, MultiSuSiE, and MESuSiE) jointly analyze European and East Asian summary statistics with separate ancestry-specific LD matrices. Four merged-LD methods (FINEMAP, SuSiE-RSS, RSparsePro, and CARMA) analyze trans-ancestry meta-analysis summary statistics with a sample-size-weighted merged reference LD matrix. **b**, Precision–recall concordance with the benchmark across the 193 loci with at least one benchmark credible set. The 389 benchmark variants with PIP > 0.1 (at 136 loci) are treated as positives. Curves vary each method’s PIP threshold from 0.01 to 0.99; only variants in that method’s credible sets count as calls. Recall is the fraction of benchmark positives a method calls; precision is the fraction of its calls that are benchmark positives. For the AUPRC (shown in the legend), precision is set to zero beyond the maximum recall attained, penalizing incomplete recovery. Symbols indicate PIP thresholds of 0.1 (open circle), 0.5 (filled circle) and 0.9 (open square). **c**, Exact recovery of the benchmark top variant at 122 loci with exactly one benchmark credible set and a top-variant PIP > 0.1. Recovery requires a method to form exactly one credible set with the same top variant. A common credible-set purity threshold (≥ 0.5) is applied to all methods. Dashed lines **indic**a**t**e group means (88.8% for the ancestry-aware methods and 62.5% for the merged-LD methods). The groups were compared using a two-sided Wilcoxon signed-rank test on paired, per-locus recovery fractions (P = 1.6 × 10⁻⁸; 60 loci favored the ancestry-aware methods, 17 favored the merged-LD methods, and 45 were tied).

We estimated LD from independent reference panels comprising 10,000 participants of European ancestry from UK Biobank^6,11^ and 12,374 whole-genome-sequenced participants of East Asian ancestry from All of Us^7,8^; neither panel included PGC3-SCZ participants. Across the same 250 loci included in the benchmark, we compared two analytical strategies (Fig. 1a). In the ancestry-aware strategy, SuSiEx, MultiSuSiE and MESuSiE jointly analyzed European and East Asian association statistics using separate ancestry-specific reference LD matrices. In the merged-LD strategy, SuSiE-RSS^5^, FINEMAP^4^, RSparsePro^12^ and CARMA^13^ were applied to trans-ancestry meta-analysis summary statistics using a single LD matrix obtained by sample-size-weighted averaging of the ancestry-specific references, following previous PGC3-SCZ fine-mapping analyses^10,14^.

We first assessed variant-level concordance with the published in-sample benchmark (hereafter “benchmark”). Among 193 loci with at least one benchmark credible set, 389 variants at 136 loci had posterior inclusion probability (PIP) greater than 0.1. Using these variants as benchmark variants, we evaluated their recovery across PIP thresholds using precision–recall analysis (Methods; Fig. 1b). SuSiEx, which uses the same model as the benchmark so that only the LD source differs, achieved an area under the precision–recall curve (AUPRC) of 0.87 with reference LD. The other ancestry-aware methods achieved 0.87 (MultiSuSiE) and 0.82 (MESuSiE), compared with 0.54–0.74 for methods using merged LD (Supplementary Table 1a). This difference persisted when strand-ambiguous variants were retained and when models allowed a higher number of putative causal signals per locus (Supplementary Figs. 2 and 3). The difference was smaller when all variants were considered regardless of credible-set membership, suggesting that the methods differed partly in which benchmark variants were included in their credible sets (Supplementary Fig. 2; Supplementary Note 1).

We next examined concordance at the credible-set level, asking whether each method reproduced the benchmark’s single credible set and its top variant. At 122 loci where the benchmark identified a single credible set with a top variant (PIP > 0.1), recovery required a method to identify exactly one credible set with the same top variant. Using ancestry-specific reference LD, SuSiEx and MultiSuSiE recovered the benchmark top variant at 92% of loci and MESuSiE at 83%, compared with 50–69% for methods using merged LD (Fig. 1c). MESuSiE’s lower recovery partly reflected its restriction to variants represented in both ancestries (Supplementary Note 2). Mean recovery was 88.8% across ancestry-aware methods versus 62.5% across merged-LD methods (P = 1.6 × 10⁻⁸). This difference persisted within the subset of 67 loci at which all seven methods identified exactly one credible set (96–99% versus 73–78%) and under alternative locus sets and credible-set criteria (Supplementary Fig. 4). To gauge how much agreement we should expect between analyses of the same dataset, we compared two published in-sample FINEMAP analyses^10,14^, which recovered each other’s top variant at 89% and 95% of single credible set loci. Our results recovered 85–89% (Supplementary Fig. 5b). Using reference LD reproduced in-sample results at a similar rate as in-sample analyses reproduced each other.

The lower concordance of merged-LD analyses could reflect either their use of reference LD or differences in how the methods model association signals. To examine the contribution of LD, we compared three previously published analyses of the same trans-ancestry GWAS using merged in-sample LD with corresponding analyses using merged reference LD. The published analyses recovered the benchmark top variant at 49–64% of loci, similar to the 52–69% obtained using merged reference LD (Supplementary Fig. 6). Conversely, when the published merged-LD results were themselves used as benchmarks, reference-LD analyses with the corresponding methods showed substantial concordance, comparable to that between independent in-sample analyses using the same model (Supplementary Fig. 5). Together, these comparisons suggest that the use of reference LD versus in-sample LD does not, by itself, explain the lower concordance of merged-LD analyses with the SuSiEx benchmark.

Importantly, the high concordance achieved using ancestry-specific reference LD was not accompanied by a systematic loss of fine-mapping precision. Among 41 benchmark loci with a top variant assigned PIP > 0.5, SuSiEx and MultiSuSiE recovered the same variant with PIP > 0.5 at 34 loci (83%), and MESuSiE at 30 loci (73%). Each ancestry-aware method confidently prioritized a different high-confidence variant at only one locus, whereas merged-LD methods recovered 54–76% of these loci and more frequently prioritized a different variant (Supplementary Fig. 7).

This high-confidence concordance was also evident at individual loci (Fig. 2). At *ATP2A2*, for example, the benchmark identified rs4766428 as the top variant in a single credible set, and all seven methods prioritized the same variant with near-certain PIP (0.97–1.00), regardless of whether ancestry-specific LD was modeled separately or merged (Fig. 2a). Among the 13 benchmark variants with PIP > 0.9, SuSiEx and MultiSuSiE recovered all 13 as the top variant of a credible set, and most other methods recovered nearly all of them (Fig. 2d). High-confidence discordance was rare: across all seven methods, only two variants received PIP > 0.9 despite benchmark PIP ≤ 0.1. Both were identified by SuSiEx at a single locus near *TMTC1*, where the association statistics for a multiallelic variant were inconsistent with reference LD (Fig. 2b; Supplementary Fig. 8). This locus also exhibited the largest discrepancy between association statistics and reference LD across the 250 loci examined (Methods; Supplementary Table 2). Removing the 27 benchmark loci with s > 0.01 in either ancestry, this one included, eliminated both calls and restored SuSiEx’s precision at the highest PIP thresholds (precision at PIP > 0.9, 0.89 to 1.00), while every method’s AUPRC changed by at most 0.02 (Supplementary Fig. 8c).

**Figure 2.**
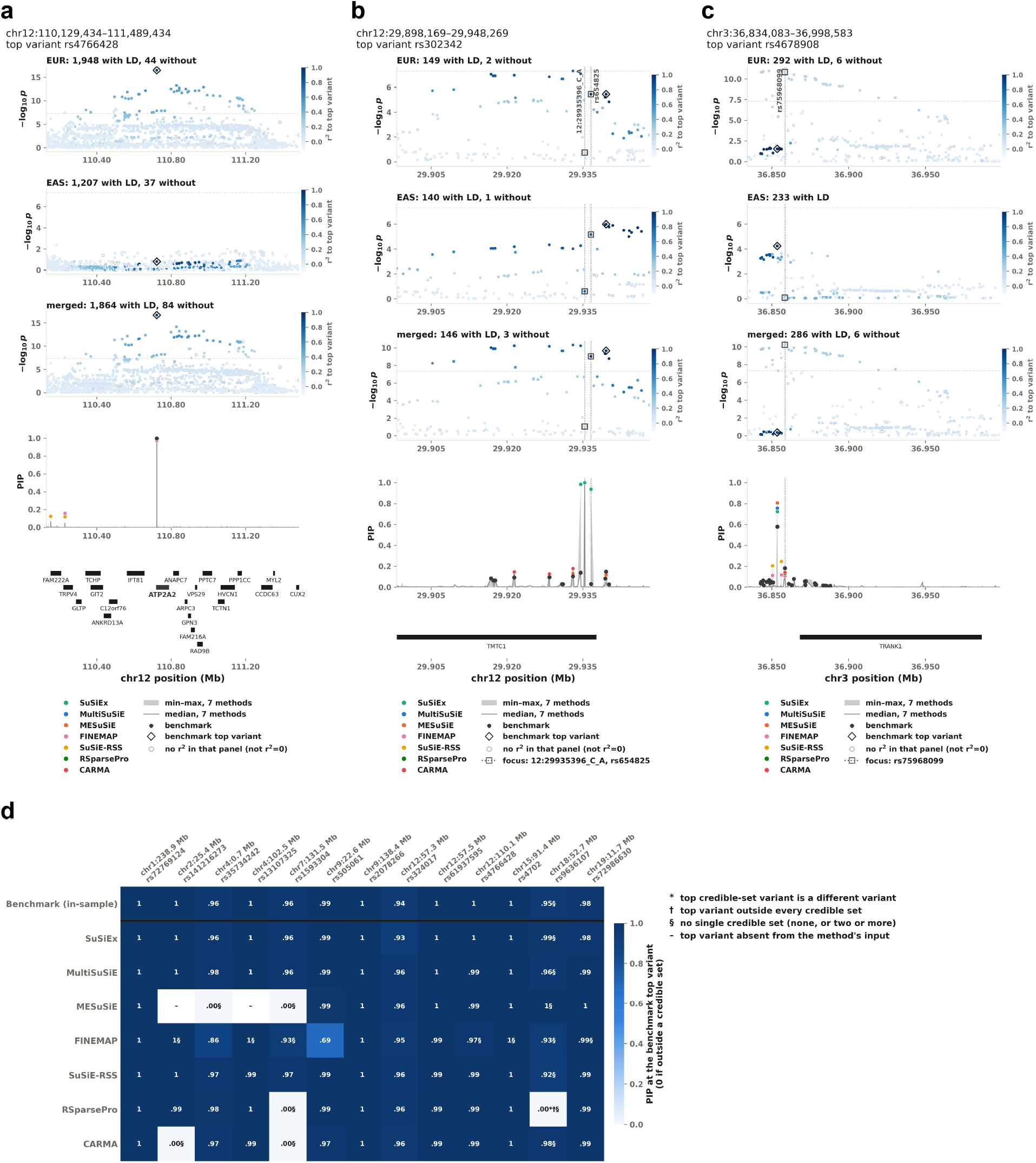
Concordance and discordance at individual loci. **a–c** Three representative loci, each shown in stacked panels: • Schizophrenia association (−log₁₀ P) in the European, East Asian and trans-ancestry meta-analyses, with variants colored by r² with the benchmark top variant (diamond) calculated using the corresponding reference LD; • Posterior inclusion probabilities (PIPs), showing benchmark PIPs in black, the median and range across the seven evaluated methods in gray, and method-specific PIPs > 0.1 as colored points; • Protein-coding genes annotated using Ensembl GRCh37; genes containing the benchmark top variant are shown in bold. Open gray circles indicate variants for which r² is unavailable in the corresponding reference panel. The dashed horizontal line marks the genome-wide significance threshold (P = 5 × 10⁻⁸). Open squares and dotted lines identify variants discussed in the text. **a**, *ATP2A2* (chr12:110.1–111.5 Mb). All seven methods place the benchmark top variant rs4766428 at PIP 0.97–1.00. **b**, *TMTC1* locus (chr12:29.90–29.95 Mb). SuSiEx assigns PIP > 0.9 to 12:29935396_C_A and rs654825, both with benchmark PIP ≤ 0.1. These are the only variants with PIP > 0.9 and benchmark PIP ≤ 0.1 across the seven methods. The site at position 29,935,396 is multiallelic, and the association statistics for 12:29935396_C_A are inconsistent with the reference LD (Supplementary Fig. 8). The East Asian summary-statistic–LD inconsistency parameter s of this locus is the highest across the 250 loci (0.076). **c**, *TRANK1* locus (chr3:36.8–37.0 Mb). The benchmark identifies two signals. The first, led by rs75968099 (square), is genome-wide significant in the European and trans-ancestry analyses and is included in a credible set by all seven methods. The second, led by benchmark top variant rs4678908 (diamond; approximately 15 kb from *TRANK1*), shows opposite association directions in European (z = −2.2) and East Asian (z = +4.0) samples, yielding a weak trans-ancestry association (z = −0.8). All three ancestry-aware methods place this variant at the top of a credible set (PIP 0.72–0.81), whereas none of the merged-LD methods includes it in a credible set. **d**, PIPs assigned by each method (rows) to the 13 benchmark variants with PIP > 0.9 (columns; one per locus, ordered by genomic position). Values are shown only for variants included in a method’s credible sets; otherwise the cell is displayed as zero. The top row, separated by a black line, shows benchmark PIPs. Symbols indicate: • * the method’s top credible-set variant is a different variant; • † the variant is outside every credible set the method formed; • § the method (or the benchmark) did not form exactly one credible set at the locus; • – the variant is absent from the method’s input.

Ancestry-aware modeling also recovered signals that could be obscured by combining ancestry-specific associations through trans-ancestry meta-analysis. At a locus near *TRANK1*, all seven methods recovered one of the two signals identified by the benchmark. The other signal showed opposite association directions in European and East Asian samples (z = −2.2 and +4.0), resulting in a weak trans-ancestry association (z = −0.8). All three ancestry-aware methods recovered this signal, whereas none of the merged-LD methods did (Fig. 2c), highlighting the value of retaining ancestry-specific association information.

Using published in-sample fine-mapping of a large multi-ancestry GWAS as a direct empirical benchmark, we show that ancestry-specific reference LD can closely reproduce in-sample fine-mapping results. The comparison with published merged-LD analyses provides complementary evidence: using in-sample rather than reference LD did not improve their concordance with the SuSiEx benchmark (Supplementary Fig. 6), while analyses using the same model showed substantial concordance even when their LD was estimated from different samples (Supplementary Fig. 5). Our evaluation focused on schizophrenia in European- and East Asian-ancestry samples with relatively large reference panels. Results were broadly similar across the European reference panels examined (Supplementary Figs. 9 and 10), and adding East Asian data improved concordance (Fig. 2c; Supplementary Fig. 11). Performance may nonetheless differ with smaller or less well-matched panels, other ancestry groups, or poorly represented variants. Because the benchmark was itself a SuSiEx analysis, our comparisons measure concordance with one in-sample analysis rather than accuracy, and may favour SuSiEx or methods with similar models; lower concordance for other methods therefore does not by itself indicate poorer performance. Likewise, precision here reflects calls not supported by the in-sample analysis: it captures false positives introduced by reference LD relative to in-sample LD, but not false positives shared with the benchmark, and absolute false-positive rates are better assessed in simulations with known causal variants^2,9^. Together, this empirical evaluation shows that lack of access to in-sample LD need not prevent multi-ancestry fine-mapping. As biobanks grow larger and more diverse, ancestry-matched reference panels offer a practical route to extending multi-ancestry fine-mapping to GWAS for which individual-level genotype data are unavailable.

## Online Methods

### GWAS summary statistics and benchmark

We used the PGC3 schizophrenia (PGC3-SCZ) European (EUR), East Asian (EAS) and trans-ancestry (“core”) meta-analysis summary statistics^10^. Effective sample sizes were 58,749 (EUR), 14,425 (EAS) and 73,174 (core) (Supplementary Fig. 1a). We analyzed the 250 autosomal genome-wide-significant loci fine-mapped in the benchmark (of 255 regions; chromosome X excluded). We used the published in-sample SuSiEx analysis^1^ as the benchmark (with full results shared by the authors). In that analysis, LD was computed per cohort (LDStore v1.1)^15^ and merged within each ancestry by effective-sample-size weighting (LDmergeFM)^10^ with 99% credible-set coverage and a minimum purity of 0.5. The benchmark identified at least one credible set at 193 of the 250 loci. At each locus, its top variant is the variant with the highest posterior inclusion probability (PIP). Throughout, “concordance” means agreement with this published in-sample result. Neither our analyses nor the benchmark establishes which variant is biologically causal.

### Reference LD panels

For European ancestry, we used the UK Biobank LD reference distributed with GCTB^11^, comprising 10,000 EUR participants. For East Asian ancestry, where no comparable dense public panel was available, we computed LD from short-read whole-genome sequences of East Asian-ancestry participants in the All of Us (AoU) Research Program. Analyses used the AoU Researcher Workbench (Controlled Tier, CDR v9). LD was computed with Hail’s hl.row_correlation on hard-called genotypes^16^. Ancestry was assigned with AoU’s ancestry_pred_other classifier^8^, which assigns 12,980 participants to East Asian ancestry. After sample-level quality control (below), 12,374 East Asian participants remained. For the sensitivity analyses in Supplementary Figs. 9 and 10, we also used two additional European reference panels: AoU European LD, computed the same way from 284,004 participants, of whom 267,101 remained after the same quality control; and the PolyFun UK Biobank reference, with 337,000 participants^9^.

### Sample-level quality control

The GCTB European reference panel was used as distributed. For the AoU panels, before computing LD we applied AoU’s precomputed exclusion lists: relatedness (a maximal independent set); genomic-QC outliers; and sex-concordance exceptions. These reduced the East Asian cohort from 12,980 to 12,374 participants (4.7%). We also assessed two data-quality issues documented in the CDR v9 release notes (https://support.researchallofus.org/hc/en-us/articles/50655639562900-All-of-Us-Genomics-Multi-omics-Quality-Report): low coverage (152 participants AoU-wide were retained despite coverage below 30×; 10 of them fall within our East Asian cohort); and missing variant sites (two GRCh38 regions have missing variant sites for some participants, but neither region overlaps any analyzed locus, after liftover in both directions).

### Harmonization

We constructed all inputs from a common variant table indexed by chromosome, GRCh37 position and the sorted allele pair. Every association statistic and every LD matrix was aligned to one reference allele from this table, with association-statistic signs flipped only during this alignment. Strand-ambiguous (A/T and C/G) variants were removed from every input, as in the benchmark, which excludes them; variants with more than two alleles were retained, also as in the benchmark (see Fig. 2b). SuSiEx accepts ancestry-specific inputs; we supplied, for each ancestry, variants with both association statistics and LD available in that ancestry. Across ancestries, SuSiEx therefore analyzed the union of these eligible variant sets. MESuSiE was run on variants present in both ancestries. The merged-LD methods were run on variants with LD in both panels and a trans-ancestry association statistic. MultiSuSiE’s variant set is described below. Per-method variant counts are in Supplementary Fig. 1b.

### Variants measured in one ancestry only (MultiSuSiE)

MultiSuSiE requires a z-score and LD for every variant in every ancestry, so a variant measured in only one ancestry must either be dropped, discarding the information it carries in the other ancestry, or be included with its missing z-score handled explicitly. We took the second approach. MultiSuSiE fits EUR and EAS jointly over one shared set of variants. We ran it on the union of the two ancestries’ variants with summary statistics, restricted to variants present in both reference LD panels. Some of these variants have a z-score in only one ancestry. Following the method’s documented treatment of missing data (multisusie_rss), we censored them in the ancestry where the z-score was missing: the z-score was set to zero, and the variant’s row and column of that ancestry’s LD matrix, including its diagonal, were set to zero. This allows the variant to contribute information from the ancestry in which it was measured without treating its missing association statistic in the other ancestry as evidence of no association.

We compared this with two alternatives. The first supplies the variant’s actual LD row with a z-score of zero, which is the library’s behavior when censoring is not applied. This treats an unmeasured variant as an observed null association. Against the benchmark it performed similarly overall (area under the precision–recall curve 0.875 versus 0.874) but made more calls outside the benchmark at high recall (83 versus 63 at a recall of 0.9). The second also includes variants absent from one ancestry’s reference panel, censored in the same way. It produced confident single-variant credible sets (PIP 1.00) on two variants with weak association (|z| ≤ 1.14), both absent from the European panel. One of them, 12:29935396_C_A, has an East Asian association inconsistent with its LD (Fig. 2b; Supplementary Fig. 8). Because the censoring procedure was unchanged, these unexpected calls were associated with admitting variants absent from one reference LD panel, rather than with a change in how missing association statistics were censored. We therefore restricted the analysis to variants with LD in both panels.

Censoring was applied to 28.9% of variant entries in East Asians and 3.0% in Europeans; about 90% of censored entries were variants without an East Asian association statistic. This approach allowed MultiSuSiE to recover two benchmark top variants that are absent from the East Asian summary statistics (rs141216273 and rs13107325; PIP ≥ 0.99). MESuSiE, restricted to variants present in both ancestries, could not analyze them (Fig. 2d).

### Ancestry-aware fine-mapping

SuSiEx^1^, MultiSuSiE^2^ and MESuSiE^3^ were run on the EUR and EAS summary statistics, with ancestry-specific summary statistics and reference LD supplied separately. All three used 99% credible-set coverage, a minimum purity of 0.5, and at most 10 single effects (L = 10) per locus. MultiSuSiE used a default cross-ancestry effect correlation of 0.75. As in the benchmark, we disabled SuSiEx’s marginal P-value filter, leaving credible-set purity (≥ 0.5) as the sole filter.

### Merged-LD fine-mapping

EUR and EAS reference LD were combined into one matrix, weighted by each ancestry’s median effective sample size at the locus. This followed the approach used in previous PGC3-SCZ fine-mapping, substituting reference LD for in-sample LD. We applied four methods to the trans-ancestry meta-analysis statistics using this merged LD matrix: two standard methods that use the supplied LD without explicitly modeling mismatch (SuSiE-RSS^5^, with L = 10 and a minimum purity of 0.5; and FINEMAP^4^ v1.4, with up to 5 causal variants and 99% credible sets, matching previous studies’ FINEMAP settings); and two methods that account for potential mismatch between the summary statistics and reference LD: RSparsePro, a latent-variable model with K = 10; and CARMA, which detects and down-weights outlier variants, run with outlier detection on, up to 10 causal variants and λ = 1/√p, with random seed 42 to ensure reproducibility of its stochastic search. All used 99% credible-set coverage.

### European-only comparison

To assess the effect of adding East Asian data under merged LD, SuSiE-RSS and FINEMAP were also run on the European summary statistics alone with UK Biobank LD, using the same settings as the merged-LD runs. These runs are compared with the merged-LD runs of the same two methods in Supplementary Fig. 11 and Supplementary Note 3, and were excluded from the primary comparison.

### Credible-set purity

Purity conventions differ between methods, and FINEMAP, RSparsePro and CARMA have no native purity filter. For top-variant recovery (Fig. 1c), every method’s credible sets were therefore held to the same criterion (Supplementary Note 4): SuSiEx’s composite purity. For each ancestry, we calculated the minimum absolute pairwise LD correlation (|r|) among variants in a credible set; composite purity was the larger of the two ancestry-specific values. We retained credible sets with composite purity ≥ 0.5. Results under each method’s own native filter are in Supplementary Fig. 4.

### Consistency of summary statistics with reference LD

At each locus we estimated the summary-statistic–LD inconsistency parameter s, which quantifies how far the observed association statistics depart from those expected under the reference LD. We used susieR’s estimate_s_rss on each ancestry’s own variant set with its own reference LD, and on the merged matrix with the trans-ancestry statistics. The median s was 0.0016 for EUR (interquartile range 0.0011–0.0025; maximum 0.014), 0.0035 for EAS (0.0018–0.0058; maximum 0.076) and 0.0005 for the merged matrix (maximum 0.004). Thirty loci exceeded 0.01, 26 in EAS and 4 in EUR. Because no established exclusion threshold for s exists (s has been evaluated as an indicator of reference-LD quality but not adopted as a filter^17^, and values up to 0.027 have been reported with reference LD judged consistent with the association statistics^18^; at PGC3 schizophrenia loci with 1000 Genomes European LD (503 individuals), s ranged from 0.006 to 0.043^19^), we retained all loci in the primary analyses and, in a sensitivity analysis, removed the 27 of these that were benchmark loci (25 EAS, 2 EUR; Supplementary Fig. 8c), using 0.01 as a conservative heuristic value applied to every locus. CARMA flagged 145 variants at 53 loci as inconsistent with the merged LD (Supplementary Note 5; Supplementary Table 3). Per-locus s values are given in Supplementary Table 2, and we examined the Fig. 2b locus with the susieR kriging diagnostic (Supplementary Fig. 8a, b).

### Concordance measures

Each was computed against the benchmark, joining variants on the harmonized key. Precision–recall (Fig. 1b): on the 193 loci, benchmark variants with PIP > 0.1 were treated as positives (389 variants at 136 loci) and all other variants analyzed by both the benchmark and a method as negatives; variants absent from the benchmark were not scored. As each method’s PIP threshold varied from 0.01 to 0.99, we computed recall (the fraction of positives called) and precision (the fraction of calls that were positives). Only credible-set members counted as calls. In a sensitivity analysis that also scored variants outside credible sets, precision was lower, likely owing to higher replication uncertainty outside credible sets (Supplementary Fig. 2; Supplementary Note 1). Each curve was summarized by its area (AUPRC), using the trapezoid rule over recall from 0 to 1, with precision set to 0 beyond the largest recall a method reached.

### Exact top-variant recovery

The primary analysis included 122 single-signal loci are those with exactly one benchmark credible set and a top-variant PIP > 0.1. A method was considered concordant only if it identified exactly one credible set whose top variant matched the benchmark top variant. Loci at which a method formed no credible set, or more than one, counted as non-concordant. The same rule was applied to the 175 loci with a single benchmark credible set, to all 193 loci (Supplementary Fig. 4), and to the 67 loci at which all seven methods formed exactly one credible set. Resolution (Supplementary Fig. 7): at the 41 loci where the benchmark top variant had PIP > 0.5, each method’s top credible-set variant was classified as the same variant at PIP > 0.5, a different variant at PIP > 0.5, or not resolved: no credible-set variant above 0.5, or no credible set. Unlike the exact top-variant recovery analysis, this did not require a single credible set. High-confidence disagreements (Supplementary Table 4) are credible-set variants with PIP > 0.9 whose benchmark PIP was ≤ 0.1.

### Published in-sample fine-mapping

To compare LD sources while accounting for differences between fine-mapping methods, we first evaluated three published analyses of the PGC3-SCZ trans-ancestry meta-analysis against the SuSiEx benchmark. Each published analysis used in-sample LD merged across cohorts. The PGC3 analysis^10^ used FINEMAP v1.4 (marginal PIPs from Supplementary Table 11d), and Mawson et al.^14^ used FINEMAP v1.4.2 and SuSiE-RSS (n = 161,405; minimum purity 0.5 for SuSiE-RSS). All three allowed at most five causal variants, used 95% coverage and report credible-set members only. We ran our merged-LD FINEMAP and SuSiE-RSS with the same maximum (Fig. 1 uses each tool’s default). Scoring followed Concordance measures, with two changes. Precision–recall used all 389 positives, counting a positive absent from a method’s output as not called (hence MESuSiE scores lower than in Fig. 1b; 25 positives lie outside its input). Top-variant recovery used each method’s own credible sets, because the common purity filter needs LD that the published results lack. PGC3 FINEMAP has no credible-set labels, so a region counted as one credible set when its expected number of causal variants was ≤ 1.5. Alleles for Mawson et al.’s variants were assigned from our variant table by rsID. Credible-set coverage (95% versus 99%) and the sample-size convention (total versus effective N) were not matched.

### Published analyses as the benchmark

As a complementary, method-matched comparison, we also used each published in-sample analysis as the benchmark for top-variant recovery by its corresponding reference-LD method (Supplementary Fig. 5). We did not use them for precision–recall, because they report no negatives and the published FINEMAP analyses give PIP = 1 to variants that the SuSiEx benchmark does not support (13 of 14 such variants in^10^, 29 of 31 in^14^), all at multi-signal loci outside the top-variant set. For this comparison, loci with a strand-ambiguous benchmark top variant were excluded, and our merged-LD FINEMAP and SuSiE-RSS were rerun at 95% coverage.

### Statistical comparison

Because all methods were evaluated at the same loci, comparisons were paired by locus. For top-variant recovery, each locus received a per-ancestry score (the fraction of the three ancestry-aware methods recovering the top variant) and a merged score (the fraction of the four merged-LD methods). The two were compared with a two-sided Wilcoxon signed-rank test, paired by locus.

### Sensitivity analyses

We repeated the analyses with strand-ambiguous variants retained, and with every variant scored rather than only credible-set members (Supplementary Fig. 2); with L = 1, 3, 5 and 10 (Supplementary Fig. 3), running SuSiEx with its multi-step option disabled, because with it enabled SuSiEx ignores L; for SuSiEx, with All of Us rather than UK Biobank European LD (Supplementary Fig. 9); for FINEMAP and SuSiE-RSS, comparing the merged-LD runs with European-only runs (Supplementary Fig. 11); and for European-only SuSiE-RSS, with each of the three European panels (Supplementary Fig. 10).

### Software

SuSiEx (commit 1db2f583), MultiSuSiE, MESuSiE, susieR (SuSiE-RSS), FINEMAP v1.4, RSparsePro, CARMA (commit 856f0fb; R 4.5.3), GCTB, Hail 0.2.135. East Asian and AoU European LD were computed on the AoU Researcher Workbench (Controlled Tier). All analyses were performed using local and cloud computing resources.

## Acknowledgements

We gratefully acknowledge All of Us participants for their contributions, without whom this research would not have been possible. We also thank the National Institutes of Health’s All of Us Research Program for making available the participant data examined in this study.

We thank the Schizophrenia Working Group of the Psychiatric Genomics Consortium and all contributing studies and participants for making the PGC3 schizophrenia summary statistics available, and Yuan et al. for sharing their fine-mapping results. European reference LD was derived from UK Biobank data and distributed with GCTB and PolyFun by their developers; we thank UK Biobank and its participants.

## Data availability

PGC3 schizophrenia summary statistics (European, East Asian, and the core European plus East Asian meta-analysis) are publicly available from the Psychiatric Genomics Consortium (https://pgc.unc.edu/for-researchers/download-results/).The published in-sample fine-mapping used as the benchmark is obtained from Yuan *et al*^1^.

The European reference LD panel (10,000 UK Biobank participants) is publicly distributed with GCTB (https://gctbhub.cloud.edu.au/data/SBayesRC/resources/GWFM/LD/Imputed13M/). The PolyFun UK Biobank reference LD used in sensitivity analyses is publicly available (https://broad-alkesgroup-ukbb-ld.s3.amazonaws.com/UKBB_LD/^9^).

East Asian and European LD from the All of Us Research Program were computed from short-read whole-genome sequences (CDR v9) on the All of Us Researcher Workbench, which is available to registered researchers through the Controlled Tier (https://www.researchallofus.org/). All of Us policy does not permit redistribution of individual-level data, so the underlying genotypes cannot be shared. The derived LD matrices remain on the Workbench and can be reproduced with our code and the participant lists described in the Methods.

Summary results are provided as Supplementary Tables 1–4. Per-variant posterior inclusion probabilities and credible sets for all methods and loci are available upon request.

## Code availability

All analysis code is available at github.com/SiweiLab/pgc-scz-finemapping-ref-ld.

## Author contributions

Q.H. performed all analyses, developed the analysis pipeline and wrote the manuscript. K.Y. provided the SuSiEx fine-mapping results used as the benchmark and provided important suggestions. J.Z. assisted with setting up the cloud computing environment. H.H. and B.M.N. provided critical input on the study design and interpretation. R.C. contributed to the study design and the interpretation of results and supervised the analysis. S.C. conceived and supervised the study and revised the manuscript. All authors reviewed and approved the final manuscript.

## Supplementary Information

### Supplementary Note 1. Scoring credible-set calls versus all variants

The primary precision–recall analysis (Fig. 1b) counts a variant as a call only when it belongs to a method’s reported credible sets. This emphasizes the variant sets most commonly used for downstream interpretation and allows comparison of credible-set recovery. PIPs outside credible sets can also be informative, but methods differ in their assignment and reporting of this residual probability. When all variants are scored regardless of credible-set membership, AUPRC values become more similar (0.69–0.71 for ancestry-aware methods and 0.62–0.71 for merged-LD methods; Supplementary Fig. 2a).

The difference is particularly evident for RSparsePro, which formed credible sets at 126 of the 193 benchmark loci. Of the 289 benchmark variants it identified, 75 were outside its reported credible sets. Including calls outside credible sets increased its AUPRC from 0.54 to 0.71, because more than half of its calls outside credible sets were benchmark variants. CARMA also assigned qualifying PIPs to 22 benchmark variants outside its credible sets, but its AUPRC changed little (0.69 to 0.70). By contrast, the ancestry-aware methods placed 96–98% of the benchmark variants they identified within credible sets. Only 5–13% of their additional calls outside credible sets matched benchmark positives; scoring all variants therefore reduced their AUPRC from 0.82–0.87 to 0.69–0.71.

The number of modeled single effects (L) further illustrates the sensitivity of this comparison to scoring conventions. Under credible-set scoring, AUPRC for the SuSiE-family methods increased markedly from L = 1 to L = 3 as additional effects recovered benchmark signals (Supplementary Fig. 3a). Beyond L = 3, AUPRC changed little for MESuSiE and SuSiE-RSS and decreased modestly by L = 10 for MultiSuSiE (0.92 at L = 5 versus 0.87 at L = 10) and SuSiEx without its multi-step procedure (0.89 versus 0.81; primary SuSiEx AUPRC = 0.87). Ancestry-aware methods outperformed merged-LD methods at L ≥ 3 under this scoring convention. Under all-variant scoring, AUPRC decreased as L increased for several methods (for example, 0.80 to 0.69 for MultiSuSiE and 0.72 to 0.62 for SuSiE-RSS; Supplementary Fig. 3b), because each additional effect spreads some probability over variants outside any credible set, which all-variant scoring counts as discordant calls. Thus, the two scoring approaches measure related but distinct aspects of concordance: recovery within reported credible sets versus agreement in PIPs across all variants.

### Supplementary Note 2. Variant sets available to each ancestry-aware method

The ancestry-aware methods differ in their eligible variant sets. SuSiEx can use ancestry-specific variant sets, whereas MultiSuSiE requires reference LD in both ancestries for every included variant; missing ancestry-specific association statistics were censored as described in Methods. MESuSiE requires variants represented in both ancestries, so it was run on their intersection (133,647 variants, versus 196,077 for MultiSuSiE and 228,397 for SuSiEx; Supplementary Fig. 1b). Consequently, MESuSiE cannot recover a benchmark top variant absent from either ancestry’s input. This explains its two absent entries in Fig. 2d and contributes to its lower exact top-variant recovery (83% versus 92%; Fig. 1c). These results should therefore be interpreted in light of differences in variant coverage as well as model performance.

### Supplementary Note 3. Adding East Asian data under merged LD

Merged-LD fine-mapping differs from European-only fine-mapping both in the inclusion of East Asian association data and in the use of ancestry-averaged rather than European LD. We compared FINEMAP and SuSiE-RSS using trans-ancestry meta-analysis statistics with merged reference LD against the same methods and settings using European summary statistics with UK Biobank LD (Methods). At the 122 single-signal loci, exact top-variant recovery increased from 51% to 67% for FINEMAP and from 50% to 69% for SuSiE-RSS; AUPRC increased from 0.60 to 0.68 and from 0.54 to 0.74, respectively (Supplementary Fig. 11). Recovery nevertheless remained below that of ancestry-aware methods (83–92%). Because both association inputs and LD change in this comparison, these results do not isolate the contribution of East Asian data from that of LD modeling. They show that the combined merged-LD analysis improves on the European-only analysis while retaining lower concordance with the SuSiEx benchmark than the ancestry-aware methods.

### Supplementary Note 4. Credible-set purity and FINEMAP

Credible-set filtering differs across methods. The SuSiE-family methods apply purity criteria, whereas FINEMAP does not have a native purity filter and can report multiple credible sets at loci where the benchmark reports one. Under native outputs, FINEMAP reported at least one credible set at every locus but reported two or more at 35 of the 122 single-signal loci; its exact top-variant recovery was 52%. Applying the common composite-purity threshold (≥ 0.5) reduced the number of loci with multiple FINEMAP credible sets to two and increased recovery to 67% (Supplementary Fig. 4), close to SuSiE-RSS on the same merged LD (69%). For this reason, Fig. 1c applies the same purity threshold to every method. For other methods, the common filter changed recovery by at most four percentage points. These comparisons demonstrate that credible-set reporting and filtering conventions materially affect exact recovery estimates, particularly for FINEMAP; they do not establish that any one method’s native output is intrinsically incorrect.

### Supplementary Note 5. Variants flagged by CARMA as inconsistent with the merged LD

Two merged-LD methods explicitly address potential disagreement between summary statistics and reference LD: RSparsePro^12^ through a latent-variable model and CARMA^13^ through outlier detection. CARMA flagged 145 variants across 53 of the 250 loci (Supplementary Table 3). These flags showed little correspondence with the independently estimated inconsistency parameter s: flagged and unflagged loci had similar merged-LD s values (medians 0.0006 and 0.0005; P = 0.4) and ancestry-specific values (P ≥ 0.26). Seven of the eight loci with the largest East Asian s values had no flagged variants, including the Fig. 2b locus. Six flagged variants were benchmark top variants with strong associations (|z| = 5.7–7.1) at loci with low merged-LD s (≤ 0.001). CARMA excluded all six from its credible sets, whereas all three ancestry-aware methods ranked each first. These observations indicate that CARMA’s outlier flags and the s diagnostic capture different aspects of model fit, and that outlier filtering can remove variants supported by the in-sample benchmark.

## Supplementary Figures

**Supplementary Figure 1.**
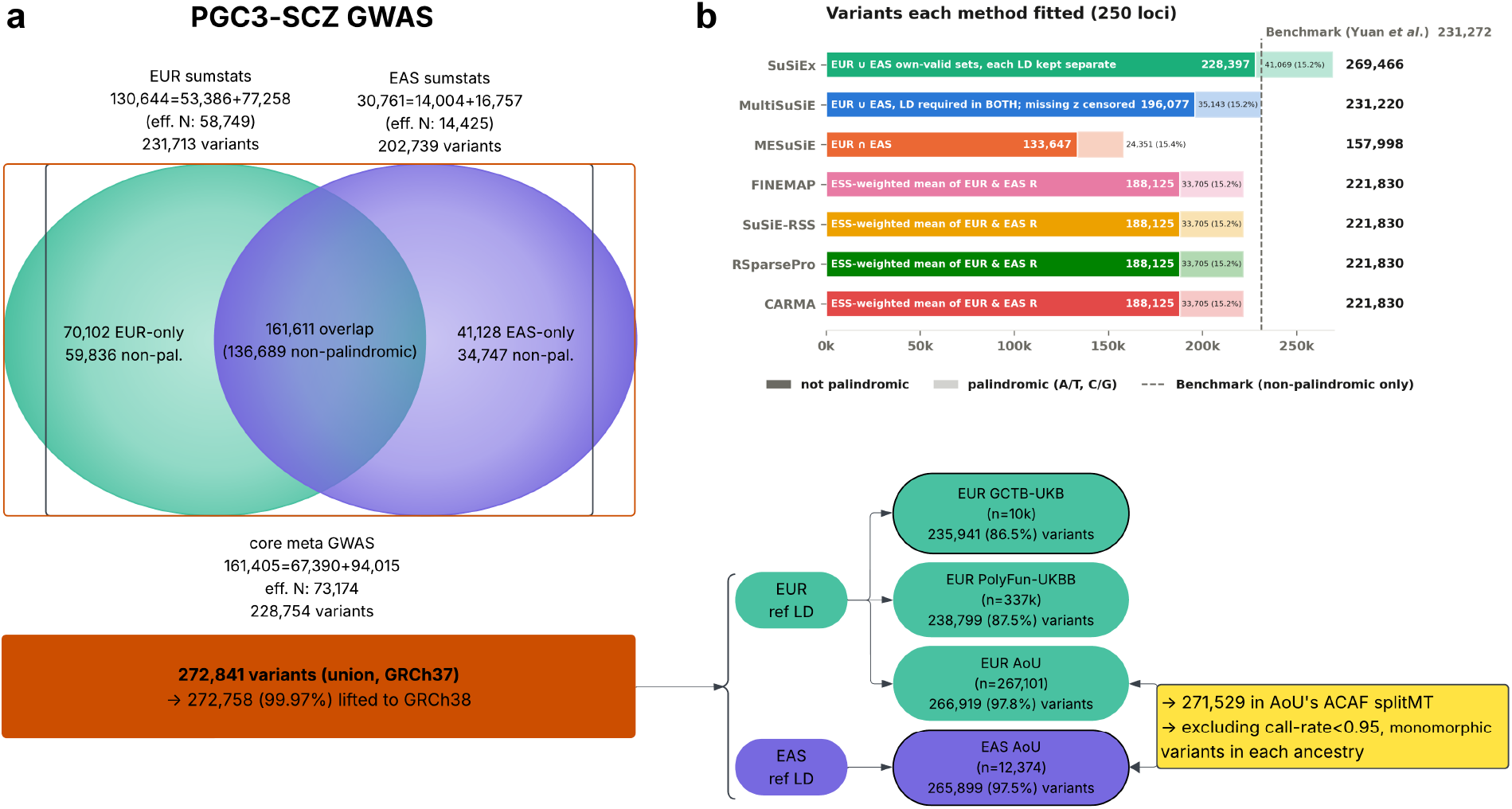
Data and variants analyzed. **a**, PGC3-SCZ European, East Asian and trans-ancestry GWAS summary statistics, including effective sample sizes, variant overlap between ancestries and the fraction of 272,841 analyzed variants covered by each reference LD panel. **b**, Number of variants included by each method across 250 loci, separated into non-strand-ambiguous variants (solid) and strand-ambiguous A/T or C/G variants (pale). The dashed line indicates the benchmark variant set (231,272 non-strand-ambiguous variants). Strand-ambiguous variants were excluded from the primary analyses.

**Supplementary Figure 2.**
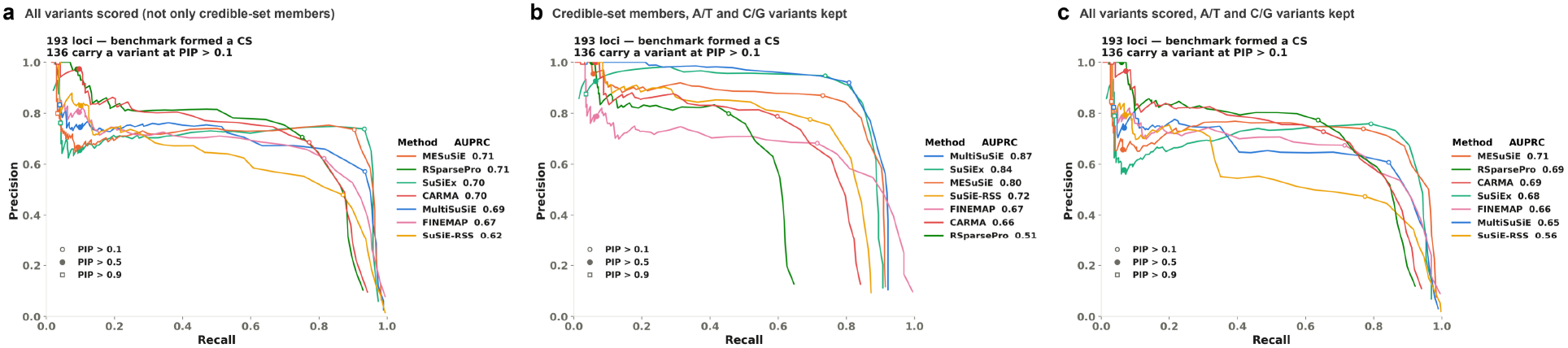
Precision–recall under alternative scoring and variant sets. Sensitivity analyses corresponding to Fig. 1b, with: **a**, all variants scored regardless of credible-set membership; **b**, strand-ambiguous A/T and C/G variants retained; **c**, both changes applied. The separation between ancestry-aware and merged-LD methods persists when strand-ambiguous variants are retained (**b**) but narrows when all variants are scored (**a**, **c**), partly reflecting differences in which benchmark variants are included in reported credible sets (Supplementary Note 1).

**Supplementary Figure 3.**
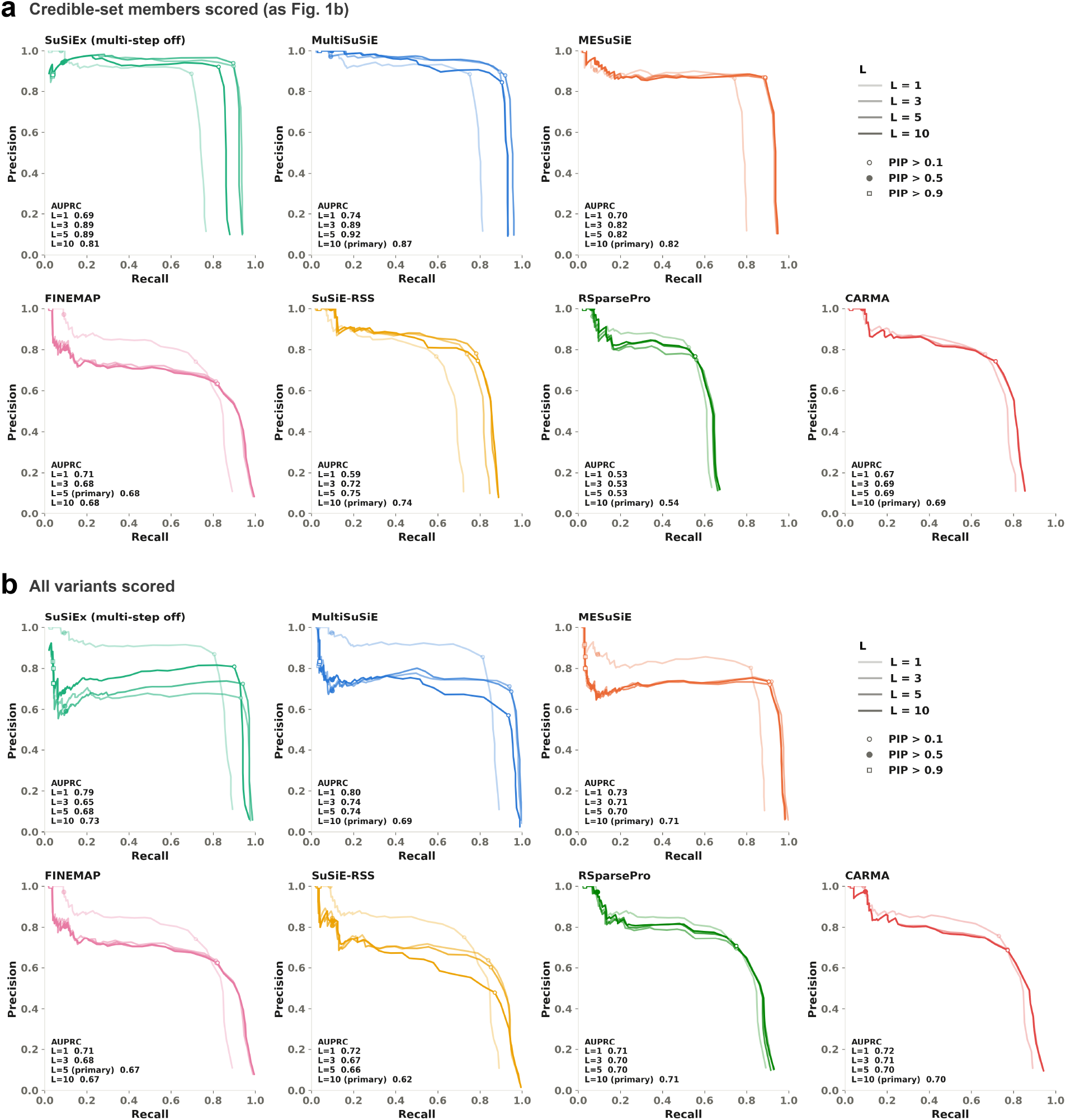
Precision–recall across the number of modelled causal effects. Precision–recall analyses as in Fig. 1b, varying the maximum number of modeled single effects (L = 1, 3, 5 or 10). **a**, only credible-set members scored; **b**, all variants scored. Each panel represents one method; line opacity distinguishes L values, and AUPRC is reported for each setting. The primary analysis used L = 10 for SuSiE-family methods (FINEMAP allowed up to five causal variants). Under credible-set scoring, AUPRC generally increased from L = 1 to L = 3 and then stabilized or declined modestly, with ancestry-aware methods outperforming merged-LD methods for L ≥ 3. Under all-variant scoring, AUPRC often decreased as L increased (Supplementary Note 1). SuSiEx was run with its multi-step option disabled in this sensitivity analysis because enabling it causes SuSiEx to ignore L; therefore, its L = 10 curve is not the primary SuSiEx result.

**Supplementary Figure 4.**
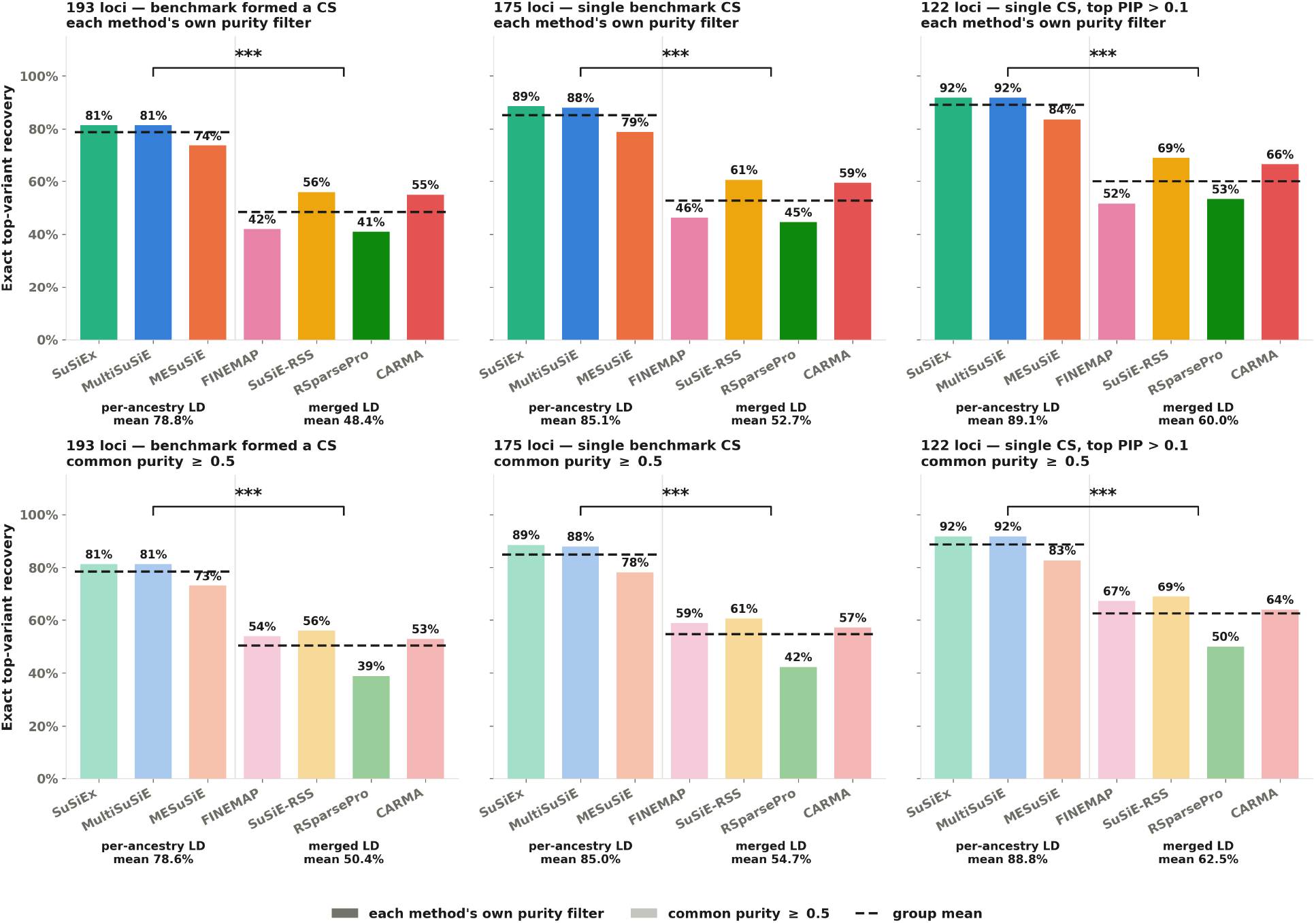
Top-variant recovery across locus sets and credible-set purity conventions. Exact recovery of the benchmark top variant, as in Fig. 1c. Columns show three locus sets: all 193 loci with benchmark credible sets, 175 loci with exactly one benchmark credible set, and the primary set of 122 loci with one benchmark credible set and top-variant PIP > 0.1. Rows show two purity conventions: each method’s native criterion (top) and a common composite purity threshold ≥ 0.5 (bottom; as in Fig. 1c). Dashed lines indicate group means. Asterisks mark the paired ancestry-aware versus merged-LD comparison (two-sided Wilcoxon signed-rank test; P ≤ 1.6 × 10⁻⁸ across all six panels; exact values in Supplementary Table 1). The common purity threshold primarily affected FINEMAP, which lacks a native purity filter.

**Supplementary Figure 5.**
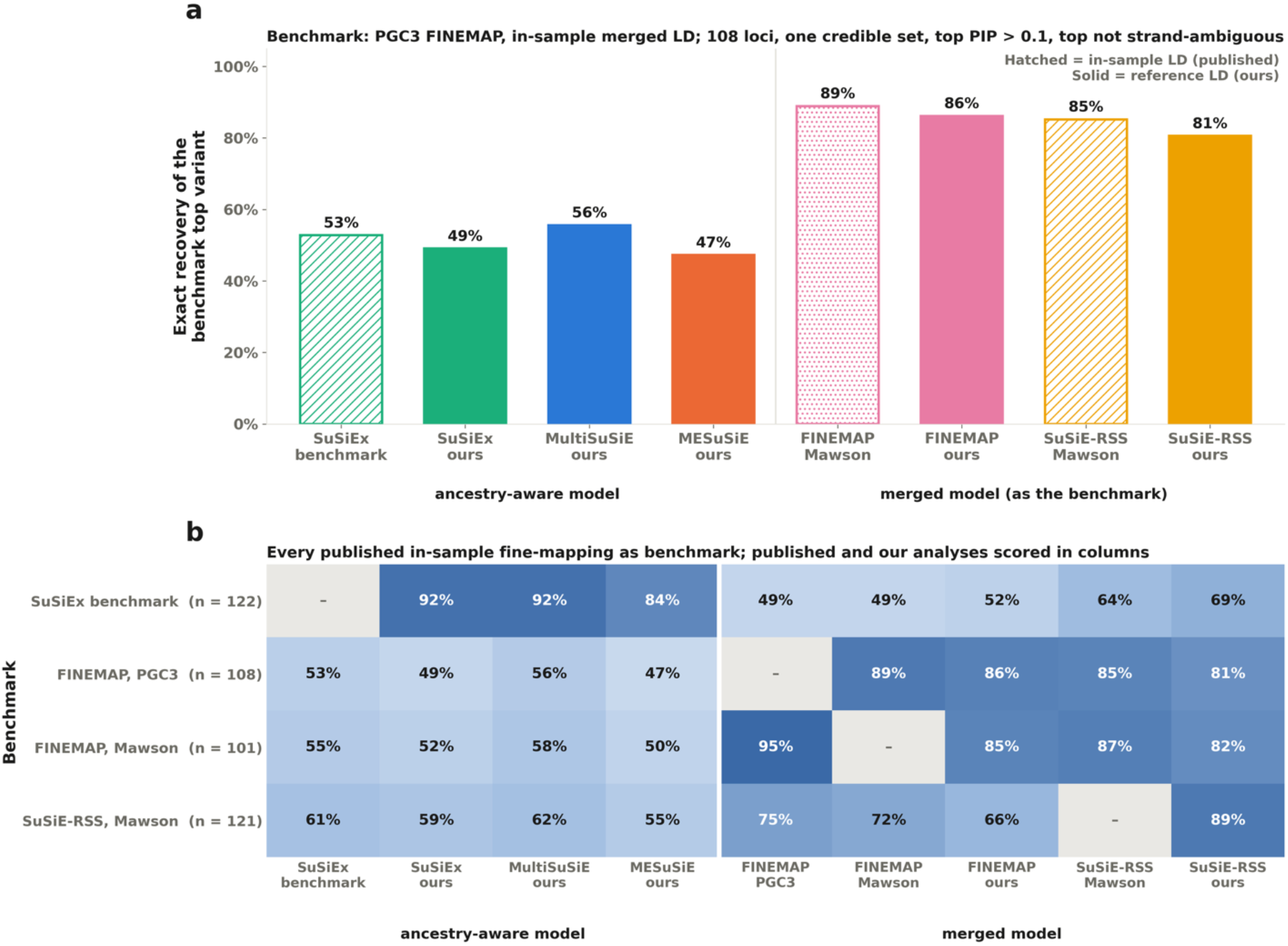
Reciprocal benchmarking against published in-sample fine-mapping. Exact recovery of the benchmark top variant at loci with one benchmark credible set and top-variant PIP > 0.1. Loci with strand-ambiguous benchmark top variants (A/T or C/G) were excluded because the published merged-LD analyses retained these variants, whereas our reference-LD analyses did not. Other benchmark top variants absent from a method’s input counted as not recovered. Each analysis used its native credible-set purity convention, as in Supplementary Fig. 6b. Our merged-LD analyses were run with up to five causal variants and with credible-set coverage matched to the benchmark (99% for SuSiEx; 95% for published merged-LD analyses). Changing coverage from 99% to 95% did not change SuSiE-RSS PIPs or FINEMAP credible-set counts. Hatched bars indicate published in-sample LD analyses; solid bars indicate our reference-LD analyses. a, Recovery against the published PGC3 FINEMAP benchmark (108 loci). b, Recovery against each published in-sample benchmark (rows; number of eligible loci indicated), evaluated across methods (columns).

**Supplementary Figure 6.**
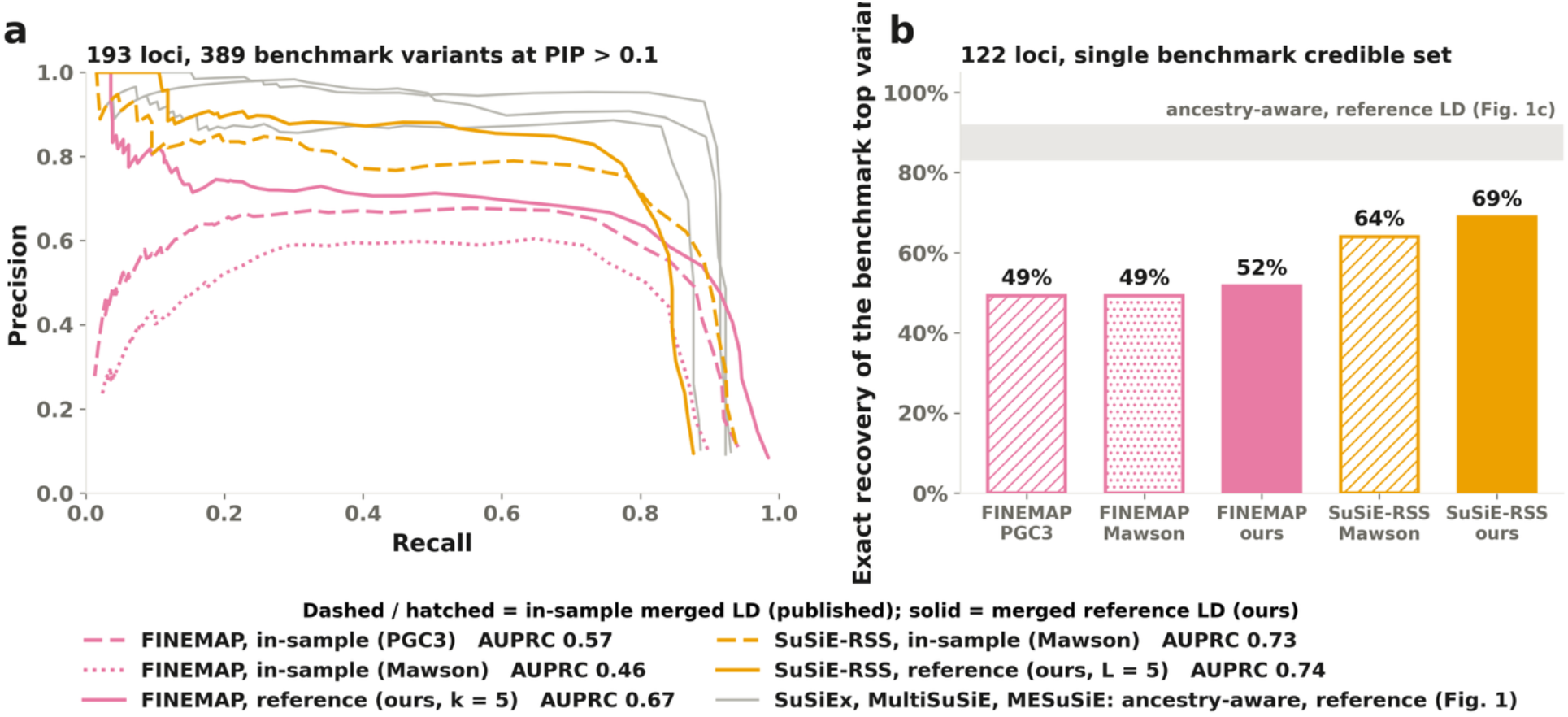
Published in-sample merged-LD fine-mapping against the benchmark. Published trans-ancestry PGC3-SCZ fine-mapping using merged in-sample LD (FINEMAP from Trubetskoy *et al.* 2022; FINEMAP and SuSiE-RSS from Mawson et al. 2026) compared with our corresponding merged-reference-LD analyses, all allowing at most five causal variants. Dashed curves and hatched bars indicate published in-sample analyses; solid curves and bars indicate reference-LD analyses. Ancestry-aware reference-LD results from Fig. 1 are shown in gray for comparison. a, Precision–recall across 193 loci, as in Fig. 1b, with all 389 benchmark-positive variants included in the denominator because published results report credible-set members only. The published FINEMAP curves begin at low precision because some variants assigned PIP = 1 at multi-signal loci were not supported by the SuSiEx benchmark (for example, chr2:200.54–201.33 Mb and chr12:123.23–123.93 Mb). b, Exact top-variant recovery across the primary 122 loci, using each method’s native credible-set criterion; the gray band indicates the ancestry-aware range (83–92%). See Methods for scoring differences and settings that could not be matched.

**Supplementary Figure 7.**
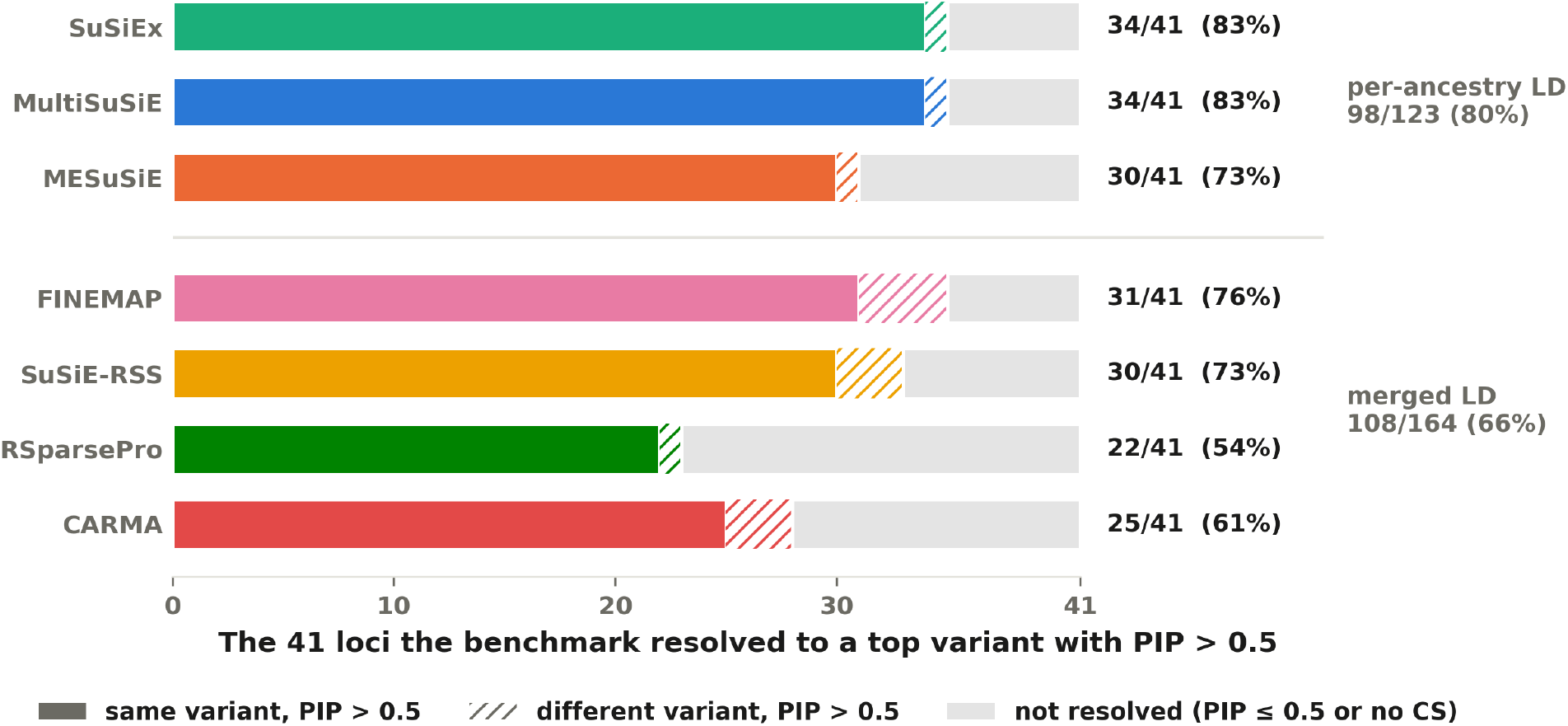
Fine-mapping resolution against the benchmark. At 41 of the 193 benchmark loci, the benchmark top variant had PIP > 0.5. For each method, bars classify these loci according to whether its top credible-set variant was the same variant with PIP > 0.5 (solid), a different variant with PIP > 0.5 (hatched), or unresolved (gray; no credible-set variant with PIP > 0.5 or no credible set). SuSiEx and MultiSuSiE recovered the benchmark top variant with PIP > 0.5 at 34 loci each (83%), and MESuSiE at 30 loci (73%); each ancestry-aware method selected a different high-confidence variant at one locus. Merged-LD methods recovered 22–31 loci (54–76%) and selected a different high-confidence variant at one to four loci. Across method–locus combinations, recovery was 98/123 (80%) for ancestry-aware methods and 108/164 (66%) for merged-LD methods. An additional 0–3 loci per method had the benchmark top variant with PIP > 0.5 when the benchmark assigned a PIP just below 0.5; these loci are not included in the plot.

**Supplementary Figure 8.**
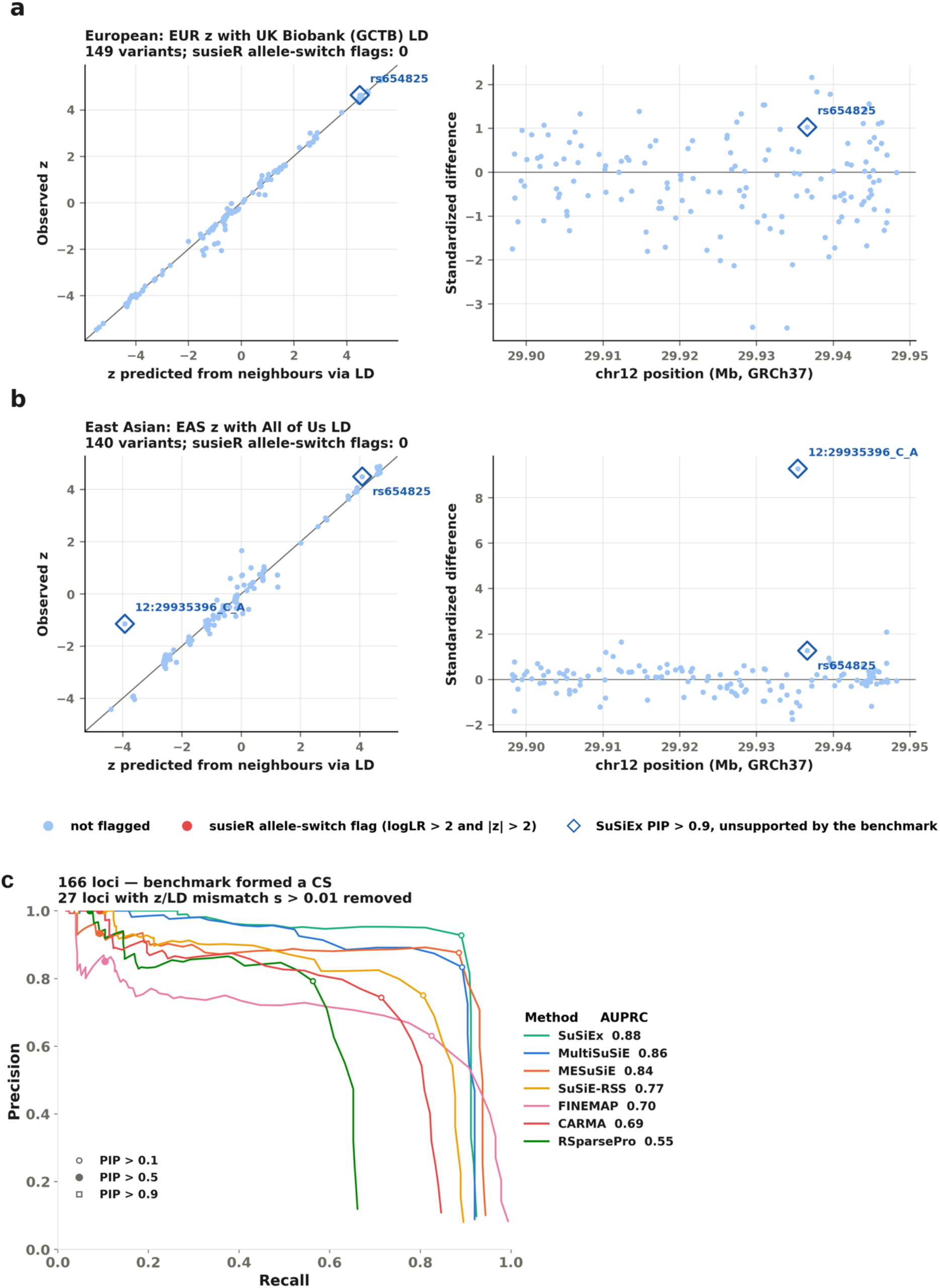
Consistency of association statistics with reference LD at the Fig. 2b locus, and fine-mapping concordance without high-s loci. Kriging diagnostics from susieR at the Fig. 2b locus (chr12:29.90–29.95 Mb), using the variants and reference LD supplied to SuSiEx for a, European and b, East Asian analyses. Left, observed z-scores plotted against z-scores predicted from neighboring variants and reference LD. Right, standardized prediction differences along the locus. Diamonds indicate two variants assigned SuSiEx PIP > 0.9 but benchmark PIP ≤ 0.1. In East Asians, the multiallelic variant 12:29935396_C_A (absent from the UK Biobank panel) had observed z = −1.1 versus predicted z = −3.9, giving the largest standardized difference at the locus (9.3). The susieR allele-switch criterion (logLR > 2 and |z| > 2; red) did not flag it, because its observed association was weak and of the same sign as predicted. The other variant, rs654825, was consistent with LD in both ancestries. Neither susieR nor CARMA flagged any variants at this locus. c, Precision–recall as in Fig. 1b, after removing the 27 benchmark loci with s > 0.01 in either ancestry (166 loci remain). The two SuSiEx calls with PIP > 0.9 and benchmark PIP ≤ 0.1 (diamonds in b) lie at one of these loci.

**Supplementary Figure 9.**
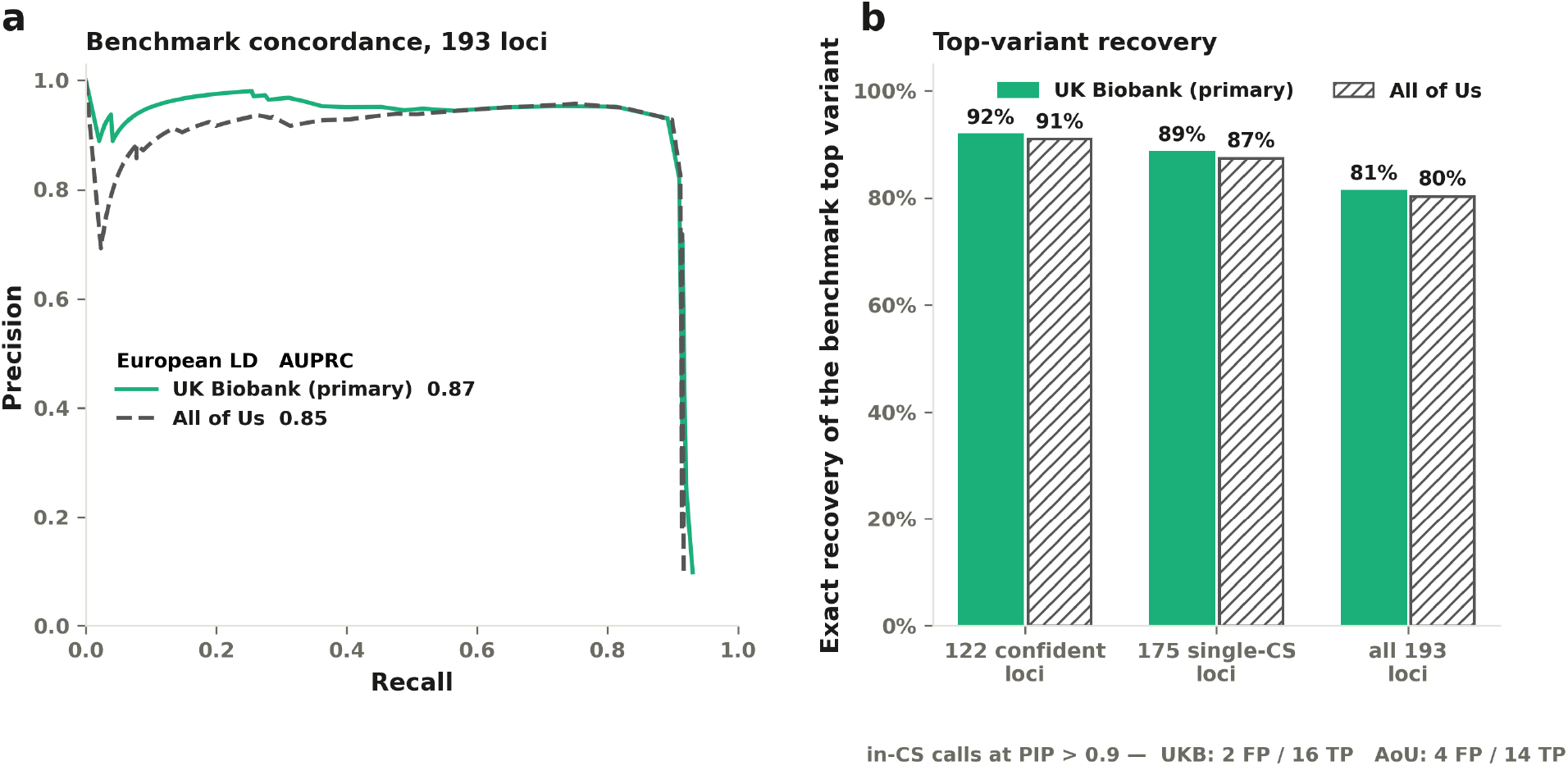
SuSiEx with UK Biobank versus All of Us European LD. SuSiEx results using European reference LD from UK Biobank (GCTB; 10,000 participants; primary analysis) or All of Us (267,101 participants after quality control), with identical East Asian reference LD from All of Us, GWAS summary statistics and fine-mapping settings. a, Precision–recall concordance with the benchmark across 193 loci, as in Fig. 1b (AUPRC 0.87 for UK Biobank and 0.85 for All of Us). b, Exact benchmark top-variant recovery across the 122, 175 and 193 locus sets, with credible-set purity evaluated using each run’s European reference panel. Below, high-confidence credible-set calls (PIP > 0.9) supported by the benchmark (TP; benchmark PIP > 0.1) or unsupported (FP; benchmark PIP ≤ 0.1): 16 TP and 2 FP with UK Biobank versus 14 TP and 4 FP with All of Us.

**Supplementary Figure 10.**
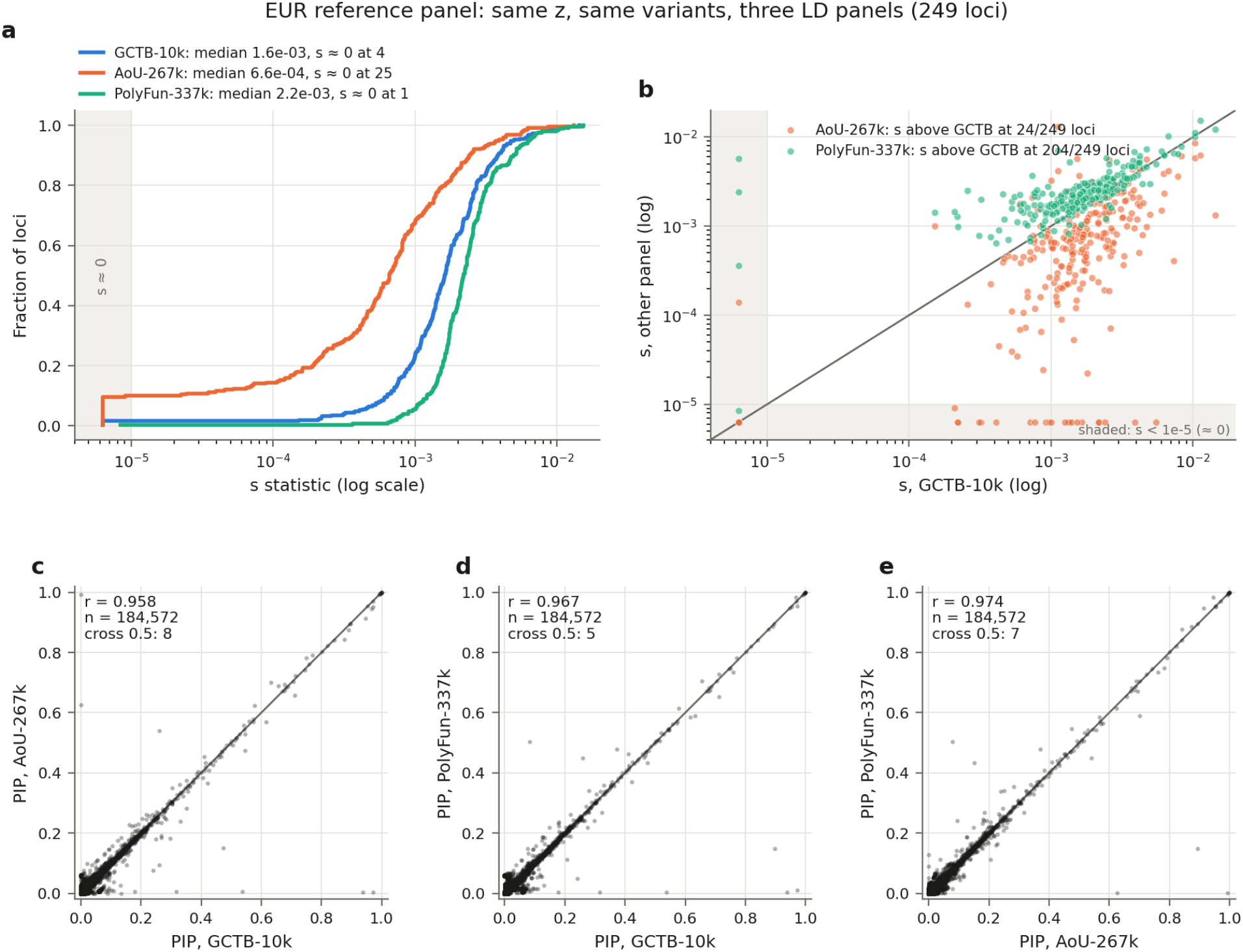
European-only fine-mapping under three European reference panels. European-only SuSiE-RSS using the same GWAS summary statistics and 184,572 variants shared across three reference panels at 249 loci (one locus absent from PolyFun): UK Biobank GCTB (10,000 participants), All of Us (267,101) and PolyFun UK Biobank (337,000). a, Cumulative distribution of the summary-statistic–LD inconsistency statistic s across loci (lower values indicate closer agreement; shaded region marks s < 10⁻⁵, effectively zero). Median s was 1.6 × 10⁻³ for GCTB, 6.6 × 10⁻⁴ for All of Us and 2.2 × 10⁻³ for PolyFun. b, Locus-level s for All of Us and PolyFun versus GCTB; s exceeded the GCTB value at 24/249 loci for All of Us and 204/249 loci for PolyFun. c–e, Pairwise comparisons of variant PIPs across panels (r = 0.958– 0.974; five to eight variants crossed PIP = 0.5 between panels). PolyFun LD matrices were not positive semidefinite at 239 loci and were used as distributed.

**Supplementary Figure 11.**
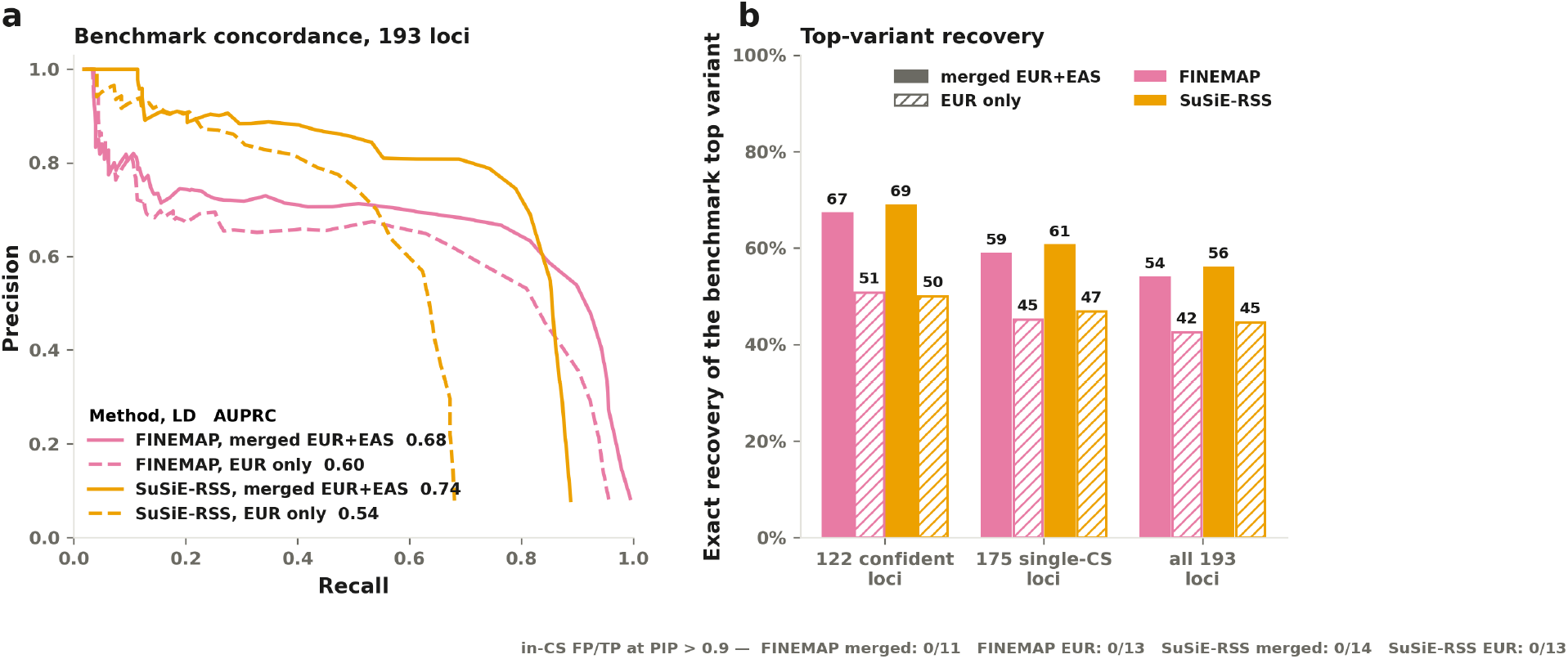
Merged LD versus European-only fine-mapping. FINEMAP and SuSiE-RSS applied to trans-ancestry meta-analysis statistics with merged European and East Asian reference LD, compared with European-only analyses using the same methods and settings with UK Biobank LD. a, Precision–recall concordance with the benchmark, as in Fig. 1b: AUPRC increased from 0.60 to 0.68 for FINEMAP and from 0.54 to 0.74 for SuSiE-RSS. b, Exact benchmark top-variant recovery, as in Fig. 1c. At the primary 122 loci, recovery increased from 51% to 67% for FINEMAP and from 50% to 69% for SuSiE-RSS, remaining below ancestry-aware methods (83–92%). None of the four analyses produced a credible-set variant with PIP > 0.9 and benchmark PIP ≤ 0.1.

## Supplementary Tables

Supplementary Tables 1–4 are provided in the accompanying Excel file, Supplementary_Tables.xlsx (one sheet per table; sheet names in brackets).

**Supplementary Table 1 | Concordance summary per method. a [ST1_concordance]**, AUPRC for each method under credible-set and all-variant scoring, with and without strand-ambiguous variants (Fig. 1b; Supplementary Fig. 2); exact top-variant recovery across the 122-, 175- and 193-locus sets under native and common purity criteria (Fig. 1c; Supplementary Fig. 4); and resolution at the 41 loci with benchmark top-variant PIP > 0.5 (Supplementary Fig. 7). **b [ST1_group_tests]**, mean recovery for each method group and paired Wilcoxon signed-rank test P values for each locus set and purity criterion.

**Supplementary Table 2 | Agreement of association statistics with reference LD per locus. [ST2_s_statistic]** For each of the 250 loci, the summary-statistic–LD inconsistency parameter *s* (estimated using susieR::estimate_s_rss) and the number of variants analyzed using European summary statistics with UK Biobank LD, East Asian summary statistics with All of Us LD, and trans-ancestry meta-analysis statistics with merged LD.

**Supplementary Table 3 | Variants CARMA flagged as inconsistent with the merged LD. a [ST3_CARMA_per_locus]**, the 53 loci with at least one CARMA-flagged variant (145 variants in total), including the number of flagged variants, merged- and ancestry-specific *s* values, and the benchmark top variant and its flag status. **b [ST3_CARMA_flagged_tops]**, the six flagged benchmark top variants, with their credible-set PIPs and top-variant status across methods. CARMA excluded all six from its credible sets, whereas all three ancestry-aware methods ranked each first. **c [ST3_CARMA_all_flagged]**, all flagged variants.

**Supplementary Table 4 | High-confidence credible-set calls. a [ST4_high_confidence]**, counts of credible-set variants with PIP > 0.5 or > 0.9 for each method, categorized by benchmark support (benchmark PIP > 0.1 versus ≤ 0.1). **b [ST4_unsupported_calls]**, the 13 credible-set calls with PIP > 0.5 and benchmark PIP ≤ 0.1 (nine from FINEMAP, two from MESuSiE and two from SuSiEx). Only the two SuSiEx calls at the Fig. 2b locus had PIP > 0.9.

